# Fate of antibiotic resistance in a large-scale pilot free-water constructed wetland supplied with treated urban wastewater

**DOI:** 10.64898/2026.12.11.773249

**Authors:** Florian Giudici, Marie-Noëlle Pons, Aïcha Hamieh, Nouceiba Adouani, Xavier Bellanger

**Affiliations:** Université de Lorraine, CNRS, LCPME, F-54000, Nancy, France; Université de Lorraine, CNRS, LRGP, F-54000, Nancy, France; LTSER France, Zone Atelier du Bassin de la Moselle, Nancy, France

**Keywords:** Antibiotic resistance genes, Constructed wetland, Microbial communities, Mobile genetic elements, Physicochemical parameters

## Abstract

The use of constructed wetlands (CWs) as nature-based tertiary treatment downstream of wastewater treatment plants (WWTPs) is increasing. The main purpose of CWs is to improve water quality by removing chemical substances, such as nitrates, nitrites, and ammonium, before the water is released into the receiving environment. However, their impact on anthropogenic antibiotic resistance remains to be explored. The pilot-scale CW under study consists of three 2-hectare ponds that receive treated water from the Grand Reims WWTP. For over a year, antibiotic resistance, bacterial communities, and physicochemical parameters were monitored in water collected at strategic points in the WWTP-CW system. The CW’s effectiveness in improving water quality was demonstrated by the 38.9% to 99% decrease of nitrogen-based substance concentrations between the inlet and outlet of the CW ponds during spring and summer. A clear shift in bacterial communities was also observed as the water flowed through the WWTP-CW system. However, during the same period, the relative abundance of a panel of antibiotic resistance genes and mobile genetic elements in the water remained unchanged. These results suggest that the bacterial community in the WWTP effluent coalesced with the freshwater environmental bacterial community in the CW and/or that there was horizontal gene transfer between them.

**IMPORTANCE:** This study of a large-scale pilot CW demonstrates the value of these nature-based tertiary treatment systems in improving the physicochemical quality of treated urban wastewater. However, the study emphasizes that these systems have a negligible impact on the abundance of antibiotic resistance determinants in flowing water. Consequently, they could serve as reservoirs of antibiotic resistance genes and sources of further dissemination of antibiotic resistance in receiving environments. This underscores the importance of enhancing our understanding of the fate of antibiotic resistance in the various types of CWs and the effect these systems have on disseminating of antibiotic resistance in receiving environments, especially in a context where conserving water resources is critical and wastewater reuse is growing.

## INTRODUCTION

Wastewater treatment plants (WWTPs) are designed to reduce the concentrations of various substances (e.g., total nitrogen, phosphorous) and parameters (e.g., chemical oxygen demand) in water prior to its release into the environment. However, WWTPs are not designed to address specific anthropogenic pollutants such as pharmaceuticals and pesticides which are often found in unchanged concentrations in the treated water (1). In the same way, anthropogenic bacteria are not specifically targeted by WWTP processes, even though a 99% reduction in bacterial biomass is usually observed (2,3). This is a global issue, given the impact of antibiotic resistance on human, animal and environmental health, which are recognized as being interconnected within the One Health concept (4–6).

Although the concentrations of antibiotic resistance genes (ARGs) are reduced by an average removal efficiency between 63% and 94% through WWTP processes (7), they remain high in WWTP effluents. Some ARGs, such as *sul1*, *tet* variants and *aadA* (3,6,8,9), are still present at significant concentrations after treatment. Mobile Genetic Elements (MGEs), such as conjugative plasmids, promote the dissemination of antibiotic resistance and should not be overlooked. Most ARGs are carried by MGEs, enabling them to be transferred between bacteria *via* horizontal gene transfer (10,11). Although integrons are not MGEs *per se*, these genetic platforms can capture and express various promoterless genes, known as gene cassettes. Class 1 integrons, the most abundant class of integrons in WWTPs (12), can carry over 500 gene cassettes, many of which encode ARGs (13). The *aacA4*, *aadA* and *aadB* gene cassettes, encoding resistance to aminoglycosides, are particularly prevalent and have previously been identified as some of the most abundant cassettes in class 1 integrons (14,15). Class 1 integrons and some of their gene cassettes are frequently monitored as proxies for anthropogenic pollution because of the antibiotic resistance genes they carry (16,17). Conjugative plasmids, such as those belonging to the IncF and IncP-1 groups, are also of interest because they are abundant in WWTPs and are able to transfer between a broad host range of bacteria, making them relevant indicators of the potential dissemination of antibiotic resistance (18–23).

WWTPs are not the only method of treating wastewater. Nature-based solutions, such as constructed wetlands (CWs), can clean up wastewater before it is released into the environment. CWs are engineered systems that differ from WWTPs in that they are low-cost, and have minimal operational requirements, such as annual pruning and occasional weeding and desludging if necessary. They have negligible energy requirements as they rarely need pumps or other electrical equipment (24). There are different types of CWs that receive treated wastewater. One type is the free water surface (25) type, also known as surface flow wetlands (SF-CW). These areas are designed with shallow water and soil that allows vegetation to growth with well-developed roots. The main purpose of the vegetation is to absorb nutrients and oxygenate the water, while also providing a habitat for wildlife and microbial communities (26). In fact, one of the defining features of SF-CWs is their direct exposure to the external environment. This allows insects, batrachians and other animals, such as waterfowl and rodents, to inhabit the site. Bacteria (mainly Proteobacteria) develop on the plants and participate in water epuration, particularly through nitrification/denitrification (27,28).

The primary goal of CWs is to reduce soluble nitrogen and phosphorus content in water, usually from 41% to 67% and from 19% to 30%, respectively, depending on the CW type (29–32). Exposing water to large areas in SF-CWs enables plant-based water purification, as well as exposure to solar ultraviolet radiation, which leads to the photodegradation of dissolved organic matter and microorganisms (32,33). Some studies have also demonstrated that flowing water through a CW can decrease the load of ARGs such as *ermB*, *sul1*, and *tetM* (34,35), and, that CWs can sometimes prevent the horizontal transfer of anthropogenic ARGs to environmental microbial communities (23).

Nowadays, urban areas can use combined WWTPs and CWs of different types to improve the quality of treated wastewater before releasing it into the environment. Although the impact of SF-CWs receiving treated water from a WWTP on the physical and chemical water parameters has already been studied, the microbiological effects of these additional treatments require further investigation (32). The aim of this study was to evaluate the fate of antibiotic resistance in a large-scale pilot surface flow wetland fed by urban WWTP effluents. To accomplish this, we monitored a large panel of physical and chemical parameters and quantified three MGEs/MGE-associated structures (class 1 integrons and IncF and IncP-1α,β plasmids) and three ARGs/gene cassettes (*aadA*, *aadB,* and *aacA4*). We performed 16S rRNA gene metabarcoding and compared microbiological parameters with physical and chemical ones to highlight correlations between the different parameters and improve our understanding of the fate of ARGs/MGEs in the WWTP-CW system.

## MATERIALS AND METHODS

### Study area

The study area is a SF-CW located in Saint-Brice-Courcelles, France (coordinates = 49°16′36.011″N, 3°58′31.553″E), downstream the Grand Reims (France) WWTP (serving 470,000 equivalent inhabitants). The SF-CW consists of three independent ponds (dimensions: 350 m by 50 m), each with a surface area of approximately 2 hectares and a mean depth of 40 cm. The ponds are supplied in parallel with WWTP-treated water. After exiting the SF-CW, the water passes through a natural reed area and a pond before being released into the final receiving environment, the Vesle River. The land on which the SF-CW was built was used to discharge wastewater and sludge for decades (36,37).

To prevent water infiltration and subsequent contamination of the water table, the soil in the ponds was compacted. Different types of plants, such as *Phragmites australis* and *Glyceria maxima,* were planted in two of the ponds to study their impact on water treatment. However, eight years after the ponds were planted and filled, most of the introduced plants have disappeared, either due to unsuccessful planting efforts or because wildlife consumed them. Now, the ponds mainly contain opportunistic plants, such as algae and duckweed.

### Sampling

Twelve sampling campaigns were conducted from October 2024 to September 2025. Each month, 500 mL of water was collected at various locations within the WWTP and the SF-CW (Fig. 1). More specifically, a 24-hour composite sample of water was collected at the WWTP inlet, and water was grabbed at the WWTP outlet, the Pond B2 inlet (B_2_I; representative of the entry of the three ponds), and the outlets of the three ponds (B_1_O, B_2_O, and B_3_O, respectively). The water samples were stored in sterile bottles, placed in coolers in the dark at 4°C, and transported to the laboratory within a maximum of 24 hours.

**FIG 1.**
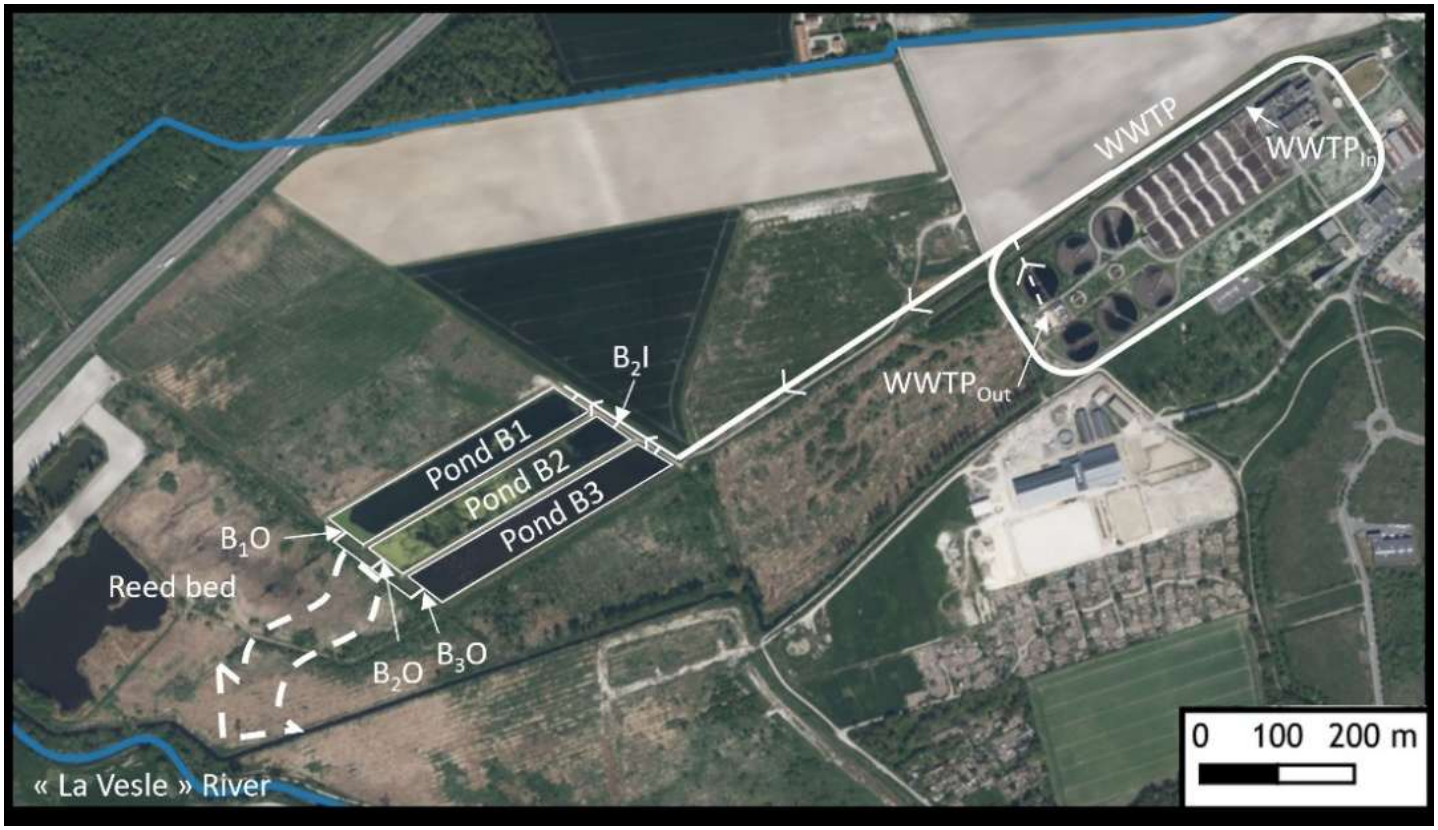
Overview of the WWTP-CW system under study and location of the sampling sites. WWTP: Wastewater Treatment Plant; WWTP_In_: WWTP Inlet; WWTP_Out_: WWTP Outlet; B_2_I: Pond B2 Inlet; B_1_O, B_2_O, and B_3_O: Outlets of the Ponds B1, B2 and B3, respectively

### Environmental DNA extraction

To extract the total genomic DNA, 100 mL of each water sample was filtered in duplicate through 0.2 µm pore size polycarbonate filters (Whatman) using a Multivac 600 filtration manifold (Rocker). Then, the filters were processed using the DNeasy PowerWater extraction kit (Qiagen) following the manufacturer’s protocol. The DNA was eluted in 100 µL of nuclease-free water and stored at −20°C until needed.

### *Escherichia coli strains,* growth conditions and plasmid DNA extraction

*Escherichia coli* strains were grown in liquid LB medium (LB Broth Miller, Difco) at 37°C with agitation at 160 rpm, and with 100 µg/mL of ampicillin when carrying recombinant plasmids. The recombinant plasmids pBELX-2 (38) and pBELX-3, which carry cloned target sequences, were extracted using the “Wizard plus SV Minipreps DNA Purification System” (Promega) following the manufacturer’s recommendations. The two plasmids were used as qPCR standards (Table S1). To do so, plasmids pBELX-2 and pBELX-3 were linearized by *NdeI* and *Bam*HI (Promega), respectively, before they were being purified with the “QIAquick PCR purification kit” (Qiagen). DNA purity and concentration were analyzed spectrophotometrically and using a QuBit4 fluorometer prior use. Extracted DNAs were stored at −20°C until use.

### Quantification of molecular markers

Real-time quantitative PCR (qPCR) was used to quantify in the extracted bacterial DNA i) the eubacterial *16S rRNA* gene, ii) three MGEs/MGE-associated structures (class 1 integrons (*intI1* gene), IncF plasmids from the group C subtypes according to Fernandez-Lopez et al. (2016) (39) (*traI* gene), and IncP-1α,β plasmids (*trfA* gene)), and iii) three class 1 integron gene cassettes (*aadA*, *aadB,* and *aacA4*). Quantifications were performed in duplicate using either the StepOnePlus Real-Time PCR System (Applied Biosystems) or the CFX96 C1000 Touch Thermal Cycler (Bio-Rad). When quantifying class 1 integrons, the following mix were used: 12.5 µL of TaqMan Universal Mix No UNG (Applied Biosystems), 10 µL of DNA, 1 µL of each primer (final concentration: 0.8 µM) and 0.5 µL of probe (final concentration: 0.2 µM). The amplification program for quantifying class 1 integrons was as follows: 2 minutes at 50°C, 10 minutes at 95°C, 45 cycles of 15 seconds at 95°C and 1 minute at 60°C. For the other targets, the reaction mixture contained 12.5 µL of Power SYBR Green PCR Master Mix (Applied Biosystems), 10 µL of diluted DNA and 1.25 µL of each primer (final concentration: 0.5 µM). The amplification program was set as follows: 10 minutes at 95°C, 45 cycles of 15 seconds at 95°C, and 1 minute at 60°C. The specificity of the PCR amplification was subsequently verified using a melting curve analysis. For this analysis, the temperature was increased in increments of 0.3°C between 60°C and 95°C. The absence of PCR inhibitors in the DNA extracts was verified by comparing the quantification of the eubacterial *16S rRNA* gene using two dilutions of each sample (typically 1/10 and 1/100). The quantities of ARGs/MGEs were normalized to the corresponding *16S rRNA* gene quantities. The quantities of ARGs/gene cassettes were also normalized to the class 1 integron quantity to inform on their abundance in this genetic platform. The primers and probe used in this study are listed in Table S1.

### 16S rDNA metabarcoding

To evaluate the changes in the bacterial communities in the water flowing through the WWTP and the SF-CW, 16S rDNA sequencing was performed using an Oxford Nanopore Technologies® MinION Mk1B device (Oxford Nanopore Technologies, Oxford, UK), equipped with a FLO-MIN114 (R10.4.1) flow cell. Libraries were prepared from extracted genomic DNA using the Rapid 16S Sequencing Kit SQK-16S114.24 (Oxford Nanopore Technologies, Oxford, UK). The libraries were quantified using a Qubit 4 Fluorometer (Thermo Fisher Scientific, USA), normalized, and processed according to the manufacturer’s instructions before being loaded onto the flow cell. Sequencing was initiated through MinKNOW, generating POD5 files. Subsequently, the high-accuracy model with barcode trimming was used subsequently to basecall these files, producing FASTQ files for further analysis. The first bioinformatic step was to filter the reads by quality (minimum Q ≥ 8) and length (1,000–2,000 bp) using ARTIC GuppyPlex (Galaxy Version 1.7.3+galaxy0). Then, the filtered reads were aligned to the human reference genome with Bowtie2 (Galaxy Version 2.5.5+galaxy0) to remove human-derived sequences, including mitochondrial 16S fragments. Only unaligned reads were retained. Next, the bacterial reads were taxonomically classified using Kraken2 (Galaxy Version 2.17.1+galaxy0) with the RefSeq Standard-Full database (version 2024-09-04), applying a confidence threshold of 0.1 and requiring a minimum of 10 hit groups. Abundance estimates were then refined using Bracken (Galaxy Version 3.1+galaxy0) with the same database for k-mer distribution.

### Measurement of physical and chemical parameters

Specific physical and chemical parameters were selected for monitoring to evaluate the impact of the CW on the water quality. These parameters, the methods and devices used to quantify them, are provided in Table S2. The values given for the duration of sunshine, quantity of photosynthetically active radiation (PAR), rainfall volume, ponds water temperature, and hydraulic retention time (HRT) in the three ponds are daily means calculated over the 10-day period ending on the day of sampling. For HRT, the water flow rate was considered the same at the inlet and the outlet of each pond and was calculated using the following formula: *HRT*(*days*) = *V*/*Q*, where V is the pond water volume (m^3^) and Q is the water flow rate (m^3^/day). All physical and chemical values are expressed as the mean ± standard deviation (SD).

### Statistical analyses

To simplify the analysis of the parameters, the 12 months of the study were grouped by season. The fall group includes October, November, and December of 2024. The winter group includes January, February, and March of 2025. The spring group includes April, May, and June of 2025. The summer group includes July, August, and September of 2025. All statistical analyses were carried out using R software, version 4.4.2 (R Development Core Team, http://www.R-project.org). Variations in physical and chemical values were calculated and expressed using the following formula: 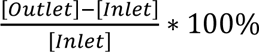. Since pH is a logarithmic magnitude, its variation was calculated as follows: Δ*pH* = *pH_outlet_* - *pH_inlet_*.

After all the datasets were log-transformed, normality and homogeneity of variances were tested using the Shapiro-Wilk and Levene tests, respectively. Based on the results of these tests, we performed a Welch, Kruskal-Wallis, or Type II analysis of variance (ANOVA) test (using either a Linear Mixed-Effects Model or a Linear Model), to determine possible significant differences between groups. Depending on the mean comparison test performed, adapted pairwise comparisons (Tukey’s HSD, Games-Howell, or Dunn) were also carried out. PERMANOVA tests were performed after a standardized normalization using the vegan 2.7.5 package to assess variability in the system’s parameters. The “adonis” function with 999 permutations and calculation of the Bray-Curtis distance metric were used to test the impact of the spatial and temporal components on relative abundances and raw physicochemical data. Spearman’s correlations were tested to highlight links between sunshine durations, PAR values, volumes of rainfall, and water temperatures and between the genetic markers. Boxplots are represented as follows: boxes represent the interquartile range (IQR), the central line represents the median, and the whiskers extend to 1.5 times the IQR. Jittered points correspond to individual samples.

The phyloseq (1.50.0) package was used for 16S rDNA sequencing analysis. Variations in physicochemical values and microbial species were represented on a heatmap using package pheatmap (version 1.0.13).

## RESULTS

### Characterization of physical and chemical parameters at the study site

The values of the monitored physical and operational parameters at the SF-CW are presented in Table 1 and Figure S1. A comparison analysis provided in Table S3 revealed that the duration of sunshine was higher in spring than in fall and winter (ANOVA, *p* = 0.007; Tukey, *p* < 0.04). The photosynthetically active radiation (PAR) values were higher in spring than in fall and winter, and higher in summer than in fall (ANOVA, *p* = 0.003; Tukey *p* < 0.03). No statistical difference was observed in the volume of rain falling during the four seasons. Although the temperature of the water in each pond varied substantially according to the seasons (ANOVA; *p* < 0.00031), no difference in temperature among the three ponds was revealed. The SF-CW was designed so that the three ponds would receive equivalent inflows of water, and the HRTs in the three ponds were expected to be similar. This was indeed the case during spring and fall; however, during summer and winter, pond B3 had a higher HRT than pond B1 (ANOVA, *p* < 0.05; Tukey *p* < 0.05). When comparing the HRT of each pond, it was similar along seasons (ANOVA tests > 0.005), except in pond B1 where a post hoc test showed a slight difference between fall and winter (Tukey; *p* = 0.06). Finally, no difference in pH variation was observed between seasons or ponds (ANOVA tests > 0.11).

**TABLE 1.** Physical and operational parameters monitored at the WWTP-CW site from October 2024 to September 2025.

| **Parameter (mean ± SD)** |  | **Fall 2024** | **Winter 2025** | **Spring 2025** | **Summer 2025** | **Mean** |
|---|---|---|---|---|---|---|
| Sunshine duration<br>(hours day<sup>-1</sup>) |  | 2.29 ± 1.76 | 4.91 ± 3.27 | 11.04 ± 0.87 | 7.68 ± 2.20 | 6.48 ± 3.88 |
| Quantity of Photosynthetically Active Radiation<br>(µmol m<sup>-2</sup> s<sup>-1</sup>) |  | 4000 ± 3000 | 6900 ± 5100 | 23100 ± 3400 | 18800 ± 6600 | 13200 ± 9300 |
| Rainfall volume (mm day<sup>-1</sup>) |  | 2.39 ± 1.94 | 1.08 ± 1.26 | 0.45 ± 0.75 | 2.59 ± 1.56 | 1.63 ± 1.55 |
| Water temperature (°C) | B<sub>1</sub>O | 10.94 ± 4.84 | 7.42 ± 2.51 | 19.22 ± 3.89 | 22.17 ± 0.40 | 14.28 ± 6.80 |
|  | B<sub>2</sub>O | 10.78 ± 4.66 | 7.17 ± 2.45 | 18.61 ± 3.33 | 21.97 ± 0.96 | 13.96 ± 6.63 |
|  | B<sub>3</sub>O | 10.47 ± 4.57 | 6.71 ± 2.58 | 19.02 ± 4.06 | 22.71 ± 2.63 | 14 ± 7.20 |
| Hydraulic Retention Time (days) | Pond B1 | 11.79 ± 7.08 | 4.48 ± 0.13 | 5.36 ± 1.54 | 3.83 ± 0.12 | 6.59 ± 4.68 |
|  | Pond B2 | 11.52 ± 0.80 | 6.12 ± 1.10 | 6.77 ± 0.75 | 9.06 ± 0 | 8.23 ± 2.53 |
|  | Pond B3 | 14.07 ± 5.49 | 11.04 ± 0.84 | 9.21 ± 2.53 | 15.04 ± 4.83 | 12.14 ± 4.15 |

*SD: standard deviation*

Then, a Spearman’s correlation analysis was performed (summarized in Table S4). As expected, water temperature in the ponds correlated with sunshine duration and PAR (Spearman’s ρ > 0.61, *p* < 0.035), revealing the link between sunshine and surface water warming. Logically, the sunshine duration and PAR were also strongly correlated (Spearman’s ρ = 0.96, *p* < 10^-15^). Additionally, there was a slight, though non-significant, anticorrelation between rainfall volume and both sunshine duration and PAR.

The main objective of the CW is to naturally improve the water quality by focusing on physical and chemical parameters. For instance, the concentration of nitrogen-based molecules is expected to decrease during the plants’ growth phase, primarily in the spring and summer. However, since the land on which the CW was built was used to discharge wastewater and sludge for decades, the soil contains high levels of As and Pb. A summary heatmap shows the variations in the physical and chemical parameters between the ponds’ inlets and outlets (Fig. 2). Some parameters, such as the concentrations of As and Pb, increased during most seasons as the water processed through the CW, except in the summer for ponds B1 and B3. The concentrations of other metals followed a less pronounced but similar trend. As expected, due to plant growth, the concentration of plant macronutrients and micronutrients, such as nitrogen-based molecules (total nitrogen, NH_4_, NO_3_ and NO_2_), phosphate, Si (for *Phragmites australis*), Ca, and Co, decreased significantly through the CW flow, especially in spring and summer. Unexpected and surprising increases were nevertheless observed in a few water samples for phosphate (summer in pond B3), Si, and Ca (summer in pond B1). These increases likely stemmed from sporadic variations in the quality of the WWTP effluent. The concentrations of other elements, such as K, Cl, Mg or Cr, remained relatively stable throughout the year and among the ponds.

**FIG 2.**
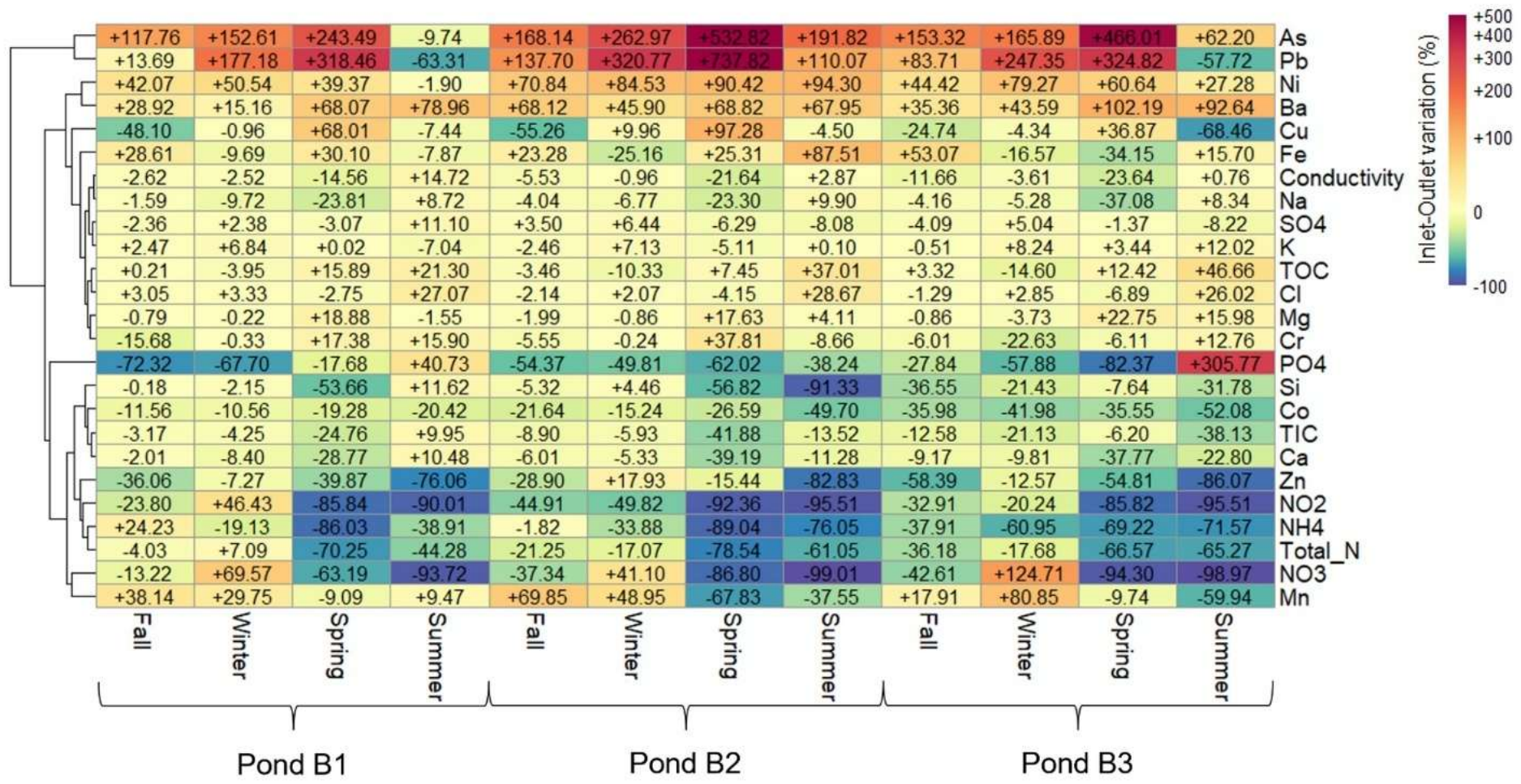
Heatmap showing the variations in the water physicochemical parameters between the ponds’ inlet and outlets at the WWTP-CW site from October 2024 to September 2025. TIC: total inorganic carbon; TOC total organic carbon

### Seasonal distribution of ARGs/MGEs

Although the studied CW is used as a complementary treatment facility downstream of the Reims WWTP, it is a non-piloted, nature-based treatment process that is likely strongly climate-dependent. As such, predicting its efficiency in removing anthropogenic ARGs/MGEs is especially difficult. This issue was addressed by collecting water samples in duplicate from six sites in the WWTP-CW system and then quantifying a restricted panel of ARGs/MGEs in the total bacterial DNA extracted from the samples.

First, the concentration of total bacterial biomass in each water sample was estimated by quantifying the eubacterial 16S rDNA by qPCR (Fig. 3). Regardless of the season considered, we observed a strong significant decrease in this concentration (over two orders of magnitude) between the WWTP inlet (WWTP_In_) and the WWTP outlet (WWTP_Out_). The values obtained from the WWTP_Out_ samples did not differ from those obtained from samples taken from the shared inlet of the ponds (B_2_I) (data provided in Table S5). This was to be expected, given that the ponds are only fed with WWTP effluent. There was no decrease in bacterial biomass concentration in the water flowing into and being released from the CW compared to B_2_I samples collected in the summer and fall. However, a small yet significant decrease was observed in the winter and spring (for the three ponds) and spring (for ponds B1 and B3). Consequently, the WWTP-CW can be considered two successive systems in which biological markers behave differently.

**FIG 3.**
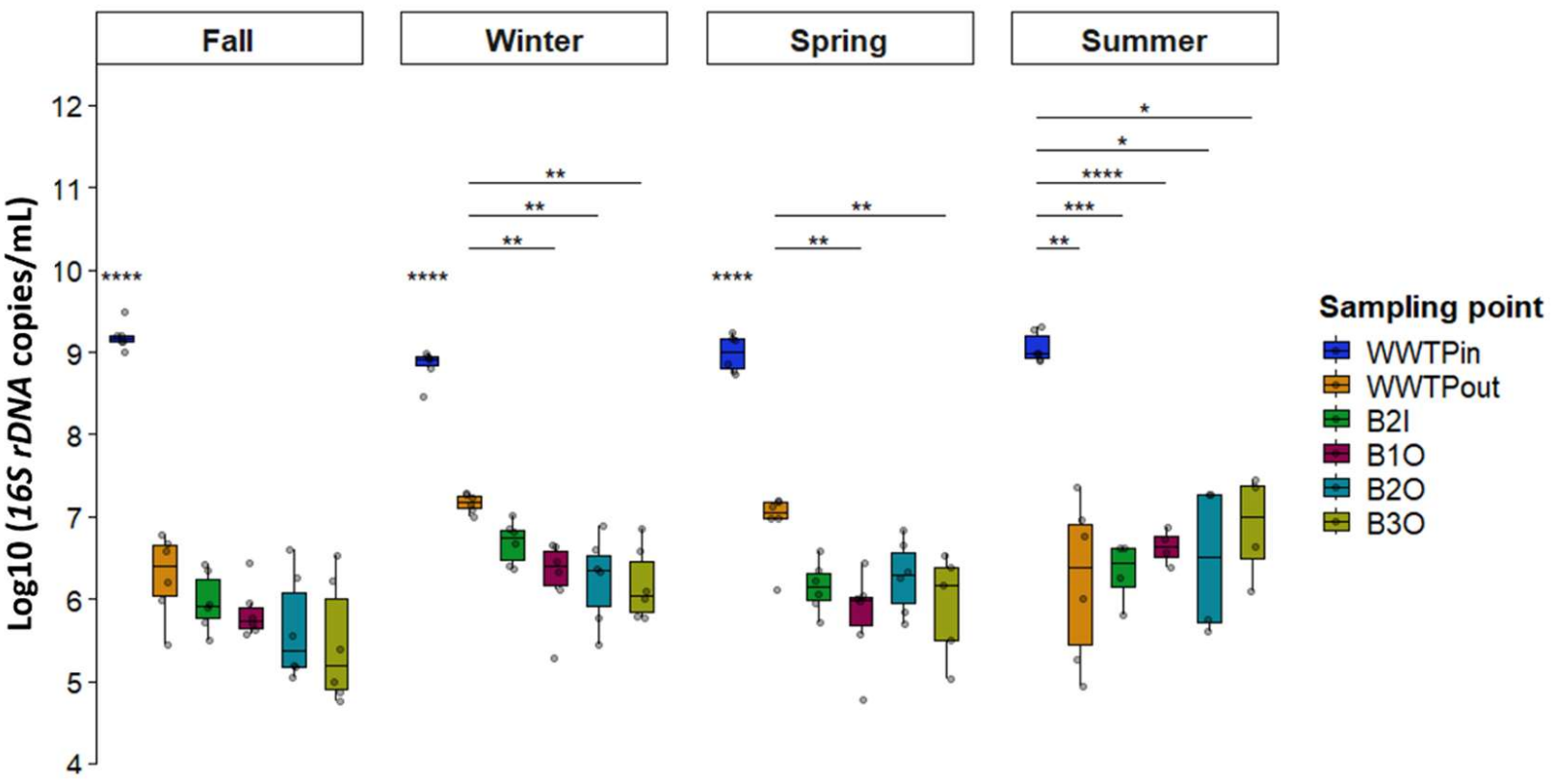
Changes in the bacterial biomass load through a comparison of *16S rDNA* abundances in water from the WWTP-CW system during the October 2024-September 2025 period. WWTP: Wastewater Treatment Plant; WWTP_In_: WWTP Inlet; WWTP_Out_: WWTP Outlet; B_2_I: Pond B2 Inlet; B_1_O, B_2_O, and B_3_O: outlet of Ponds B1, B2, and B3, respectively. *: p < 0.05; **: p < 0.01; ***: p < 0.001; ****: p < 0.0001

Next, we quantified a deliberately small panel of six ARGs/MGEs and evaluated the fate of these antibiotic resistance markers in the WWTP-CW system. The first two quantified markers were the IncFc (*traI* gene) and IncP-1α,β (*trfA* gene) conjugative plasmids. The abundance of class 1 integrons (*intI1* gene) was also determined. These integrons are prevalent in WWTP samples and carry multiple resistance cassettes, including *aacA4*, *aadA*, and *aadB*, which we quantified as well. While their abundance is usually expressed as ‘copies per copy of 16S rDNA’, to indicate their abundance in a bacterial population, it can also be expressed as ‘copies per copy of *intI1* gene’ to indicate their abundance in cassette arrays within class 1 integrons. This second method of expressing the quantification of gene cassettes provides complementary information that can reveal the entry of anthropogenic bacterial pollution carrying distinctive cassette arrays into an ecosystem, as recently illustrated in de la Cruz-Barrón et al (2026).

The MGE quantification results (Fig. 4) revealed significant differences, particularly between the WWTP intlet and the other sampling points of the WWTP-CW system. Significant decreases in the relative abundance of class 1 integrons (Fig. 4A) were shown between the WWTP intlet and the outlets of pond B2 and/or pond B3 (B_2_O and/or B_3_O) during every season. However, only two decreases in relative abundance were obtained between the WWTP outlet and the outlet of ponds B2 and B3 in fall and winter. Only one decrease was shown in the WWTP in summer, and no difference in relative abundance of class 1 integrons was shown in the CW (inlet vs. oulets), regardless of the season. Although there was no decrease observed at the pond B1 outlet (B_1_O), these results suggest that the dual WWTP-CW system is more effective at reducing the relative abundance of class 1 integrons than its two components considered separately. Although the relative abundances of IncP-1α,β plasmids between the inlet and outlet of the WWTP-CW system did not differ significantly during fall or summer (Fig. 4C), the results obtained for spring and winter are consistent with those obtained for class 1 integrons. During these two seasons, the relative abundance of IncP-1α,β plasmids decreased between the WWTP (WWTP_In_ and/or WWTP_Out_) and the outlet of ponds B1, B2, and/or B3. However, the results for IncFc plasmid relative abundances (Fig. 4B) contradict the previous two, showing a significant increase between the WWTP inlet and outlet in fall, and revealing no difference for the other three seasons.

**FIG 4.**
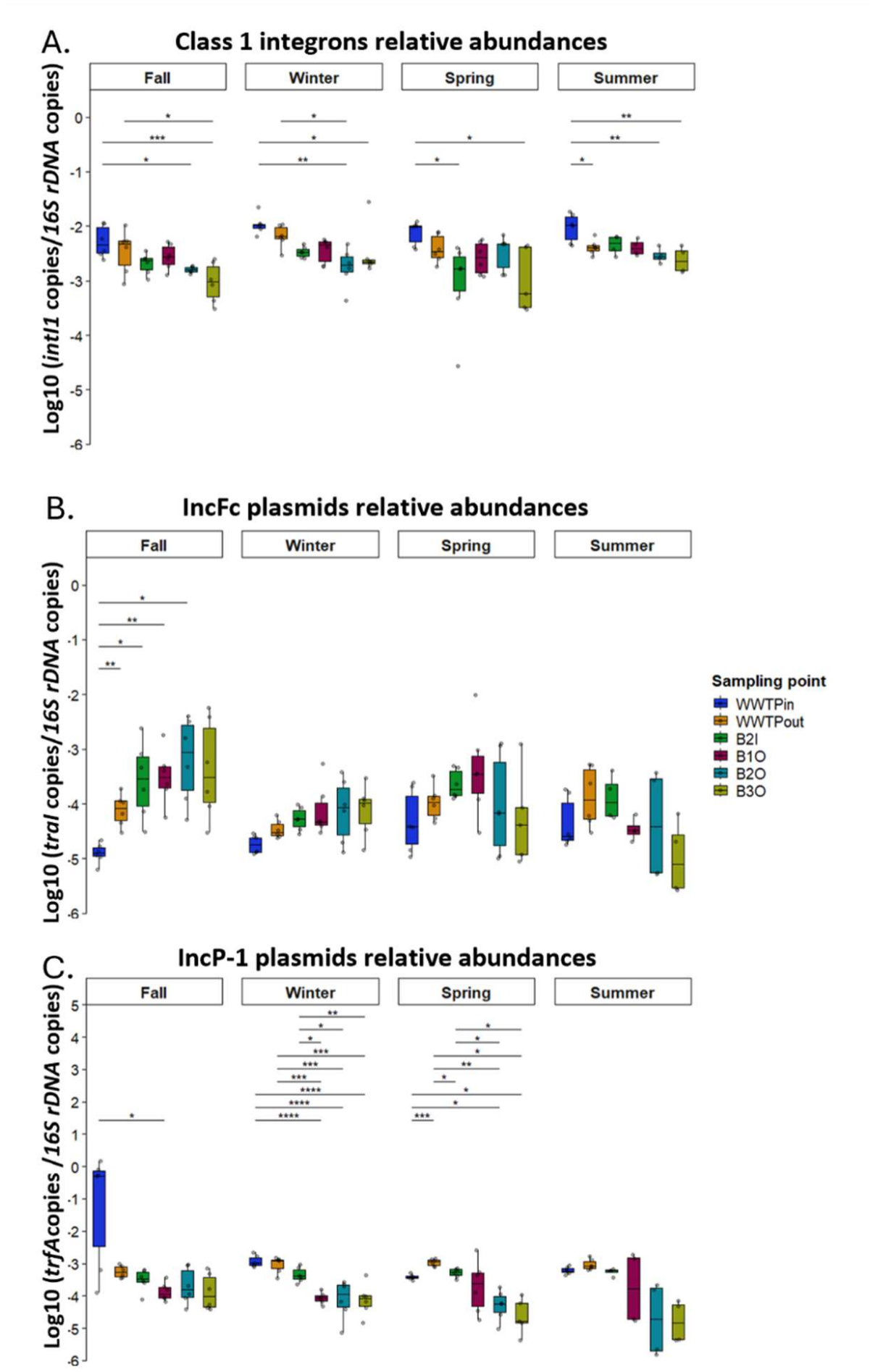
Relative abundances of (A) class 1 integrons, (B) IncF and (C) IncP-1α,β plasmids in water collected at the WWTP-CW site from October 2024 to September 2025. WWTP: Wastewater Treatment Plant; WWTP_In_: WWTP Inlet; WWTP_Out_: WWTP Outlet; B_2_I: Pond B2 Inlet; B_1_O, B_2_O, and B_3_O: outlet of Ponds B1, B2, and B3, respectively. *: p < 0.05; **: p < 0.01; ***: p < 0.001; ****: p < 0.0001

The relative abundances of three prevalent class 1 integron gene cassettes (*aacA4*, *aadA*, and *aadB*) were investigated to inform on the composition of the cassette arrays within these integrons. These cassettes are frequently found in bacterial isolates from WWTPs and are often carried by integron-carrying MGEs, such as IncP-1 plasmids. Quantifying the three cassettes in the water samples revealed differences in their relative abundances, particularly between the WWTP inlet and outlet (Fig. 5). Decreases in the relative abundance of *aacA4* (Fig. 5A) and *aadA* (Fig. 5B) genes were seen, primarily in winter and summer. Meanwhile, the *aadB* relative abundance (Fig. 5C) increased throughout every season. Once the water was released from the WWTP or reached the CW, very few additional variations in the cassette relative abundances were observed. It is notably the case for that of the *aadA* gene in spring and in pond B2, and for the *aadB* gene in winter and in the three ponds. These differences in gene cassette relative abundances were even more pronounced when comparing the WWTP inlet to the outlet of the three ponds.

**FIG 5.**
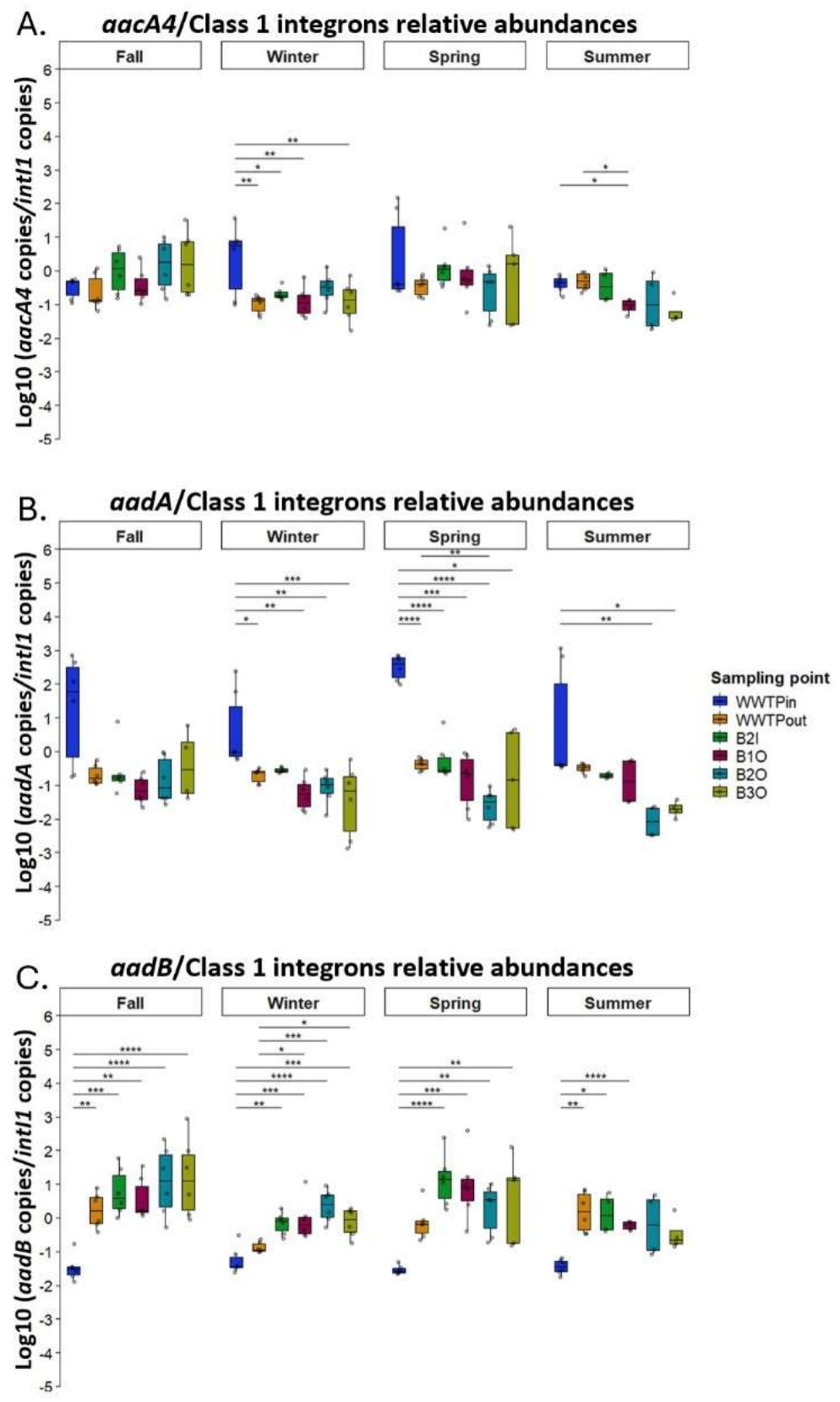
Abundances of (A) *aacA4*, (B) *aadA*, and (C) *aadB* gene cassettes relative to the class 1 integron (*intI1* gene) copy number in water collected at the WWTP-CW site from October 2024 to September 2025. WWTP: Wastewater Treatment Plant; WWTP_In_: WWTP Inlet; WWTP_Out_: WWTP Outlet; B_2_I: Pond B2 Inlet; B_1_O, B_2_O, and B_3_O: outlet of Ponds B1, B2, and B3, respectively. *: p < 0.05; **: p < 0.01; ***: p < 0.001; ****: p < 0.0001

This suggests that there were few to no changes in the composition of cassette arrays that occurred in class 1 integrons in the CW, as opposed to what was seen in the WWTP.

The correlations between the abundance of the ARGs/MGEs in the CW over the seasons were investigated and provided in Fig. S2. When analyzing the absolute abundances (gene copies/mL of water) at the ponds’ outlets, only a few positive correlations were observed, primarily between the 16S rRNA and *intI1* genes, as well as between the *aacA4* and *aadB* gene cassettes.

These observations suggest that this method of expressing the data is not very informative. When analyzing the relative abundances (gene copies per 16S rRNA gene copies or gene copies per *intI1* gene copies) at the ponds’ outlets and the variations in abundance (inlet vs. outlets) in the CW, positive correlations were confirmed between the *aacA4* and *aadB* gene cassettes. Others were revealed between these two cassettes and the *aadA* cassette in ponds B2 and B3. Additionally, negative correlations were observed between the relative abundance of class 1 integrons and those of the three gene cassettes, but only when the data were expressed as ‘gene cassette copies/*intI1* gene copies’. This suggests that the abundance of class 1 integrons is decoupled from the composition of their cassette arrays, and that focusing solely on their abundance can obscure their origin. As such, expressing the gene cassette abundances as ‘gene copies/*intI1* gene copies’ is relevant. Finally, positive correlations were shown between IncFc plasmid abundance with that of the three gene cassettes, while very few correlations were shown with the abundance of either IncP-1α,β plasmids or class 1 integrons. This shows that these proxies are complementary in monitoring antibiotic resistance in the environment.

### Comparison between genetic, physical and chemical parameters

To better understand the changes in the water flowing through the CW, we compared its physical, chemical and microbial associated data. Our goal was to identify the main explanatory factors or drivers, and to find possible correlations between them. This analysis focused on the sampling points within the CW; the WWTP inlet and outlet were not considered.

First, we used PERMANOVA tests to examine the effects of two parameters: the “date of sampling” parameter, measured in months, and the “inlet vs. outlets” parameter, representing the variations in the data obtained from the ponds’ inlet and the three grouped outlets (B_2_I vs. B_1_O, B_2_O, and B_3_O). This was done to determine how these parameters affect the distribution of the ARG/MGE abundances and the physicochemical values. A complete PERMANOVA model testing the combination of these two parameters explained 53.34% of the variability in the water-associated data (*p* = 0.001), highlighting the importance of spatiotemporal parameters in this study. The marginal effects analysis (Table 2) revealed that the “date of sampling” component was the primary source of variation in the water data (R^2^ = 0.445; *p* = 0.001). The spatial parameter was also a source of variation (R^2^ = 0.088; *p* = 0.001). This indicates that there is a difference between data from the inlet and outlets of the ponds, taking temporality into account. Furthermore, the betadisper test revealed no heterogeneity in the water-associated data according to the “date of sampling” or the “inlet vs. outlets” values (*p* = 0.086 and 0.220, respectively).

**TABLE 2.** Effects of the sampling date and sampling site position on ARG/MGE abundances and physicochemical values in the CW water assessed by PERMANOVA.

| **PERMANOVA model** | **Parameter** | **df** | **R<sup>2</sup>** | **F-value** | ***p*** |
|---|---|---|---|---|---|
| Campaign + Inlet vs. outlets | Campaign | 10 | 0.445 | 3.054 | 0.001 |
|  | Inlet vs. outlets | 1 | 0.088 | 6.039 | 0.001 |
| Campaign + Pond outlets | Campaign | 10 | 0.589 | 3.395 | 0.001 |
|  | Pond outlets | 2 | 0.064 | 1.851 | 0.023 |

*The considered parameters were the sampling date ("Campaign"; in month), pond repartition (B1, B2, B3), and sampling point position within the CW ("Inlet vs. Outlet").*

Another PERMANOVA test was performed to assess the effect of the “pond’s outlet” parameter (B_1_O vs. B_2_O vs. B_3_O) while controlling for the “date of sampling” component. This test showed significant differences in values from the different ponds’ outlets (*p* ≤ 0.023). The temporal parameter again had a significant impact on the model (R² = 65%), emphasizing the importance of seasonality.

The physical, chemical and microbial data were analyzed further to determine which of them better explained the differences in values from the ponds’ inlet and outlet (Table 3). When all the data were considered together, each outlet was significantly different from the inlet (*p* = 0.001), with high variability explained by the model (R² > 0.67). A similar result was obtained when only the physicochemical data were analyzed (*p* = 0.001; R² > 0.68). However, when only the microbial data were considered, no significant difference was observed for ponds B1, B2, and B3 (*p* ≥ 0.055; R² > 0.56). Finally, the results of the betadisper tests validated the adonis tests (*p* ≥ 0.095).

**TABLE 3.** Global variations of the inlet vs. outlet data obtained from the CW ponds assessed by PERMANOVA.

| **Pond** | **All parameters included** |  | **Only genetic markers** |  | **Only physical-chemical** |  |
|  | Adonis2 test | Betadisper test | Adonis2 test | Betadisper test | Adonis2 test | Betadisper test |
|---|---|---|---|---|---|---|
| Pond 1 | R<sup>2</sup> = 0.678<br>*p* = 0.001 (\*\*\*) | 0.507 | R<sup>2</sup> = 0.562<br>*p* = 0.205 | 0.700 | R<sup>2</sup> = 0.705<br>*p* = 0.001 (\*\*\*) | 0.421 |
| Pond 2 | R<sup>2</sup> = 0.674<br>*p* = 0.001 (\*\*\*) | 0.236 | R<sup>2</sup> = 0.615<br>*p* = 0.118 | 0.952 | R<sup>2</sup> = 0.688<br>*p* = 0.002 (\*\*) | 0.192 |
| Pond 3 | R<sup>2</sup> = 0.681<br>*p* = 0.001 (\*\*\*) | 0.095 | R<sup>2</sup> = 0.647<br>*p* = 0.055 | 0.360 | R<sup>2</sup> = 0.688<br>*p* = 0.001 (\*\*\*) | 0.342 |

\*: p ≤ 0.05; \*\*: p ≤ 0.01; \*\*\*: p ≤ 0.001

The distribution of ARG/MGE abundances and physicochemical parameters in the three ponds was assessed according to the season using Principal Coordinate Analysis (PCoA, Fig. 6). Since the data from the entry of the ponds (B_2_I) were shared among the three ponds, they were removed from the analysis, and only the data from the ponds’ outlets were compared. In this figure, the two principal components explained 43.1% of the global multivariate structure. PCoA shows high multivariate dispersion in spring and summer, represented by wider ellipses. Conversely, during winter, the data are more homogeneous and form a tighter ellipse. The concentrations of nitrogen-based molecules (NH_4_, N_total, NO_2_, NO_3_) are highly correlated in this multivariate analysis and form a cluster with the Mg, Zn, and Si concentrations. These variables are associated with fall samples, suggesting a greater contribution of these elements in this side of the multivariate space. Most ARG/MGE abundances, except for class 1 integrons, are quite correlated and cluster with the pH value and SO_4_ concentration. This cluster is located between fall, spring, and summer, indicating that the corresponding values were higher during these seasons. Conversely, these values were lower during winter; the ellipse corresponding to this season is on the opposite side on the PCoA. The abundance of class 1 integrons remains at the center of the PCoA and was not impacted by seasonality. The other ARG/MGE abundances are also quite close to the center of the PCoA compared to the physicochemical parameters. This suggests that, if these abundances were subjected to seasonality, the seasonal effect on them would be minimal compared to the effect on physicochemical parameters. This observation aligns with the PERMANOVA analysis, which reveals minimal variation in the ARG/MGE abundances between the ponds’ inlet and outlets. Thus, it is confirmed that these markers fluctuate only slightly in the CW system.

**FIG 6.**
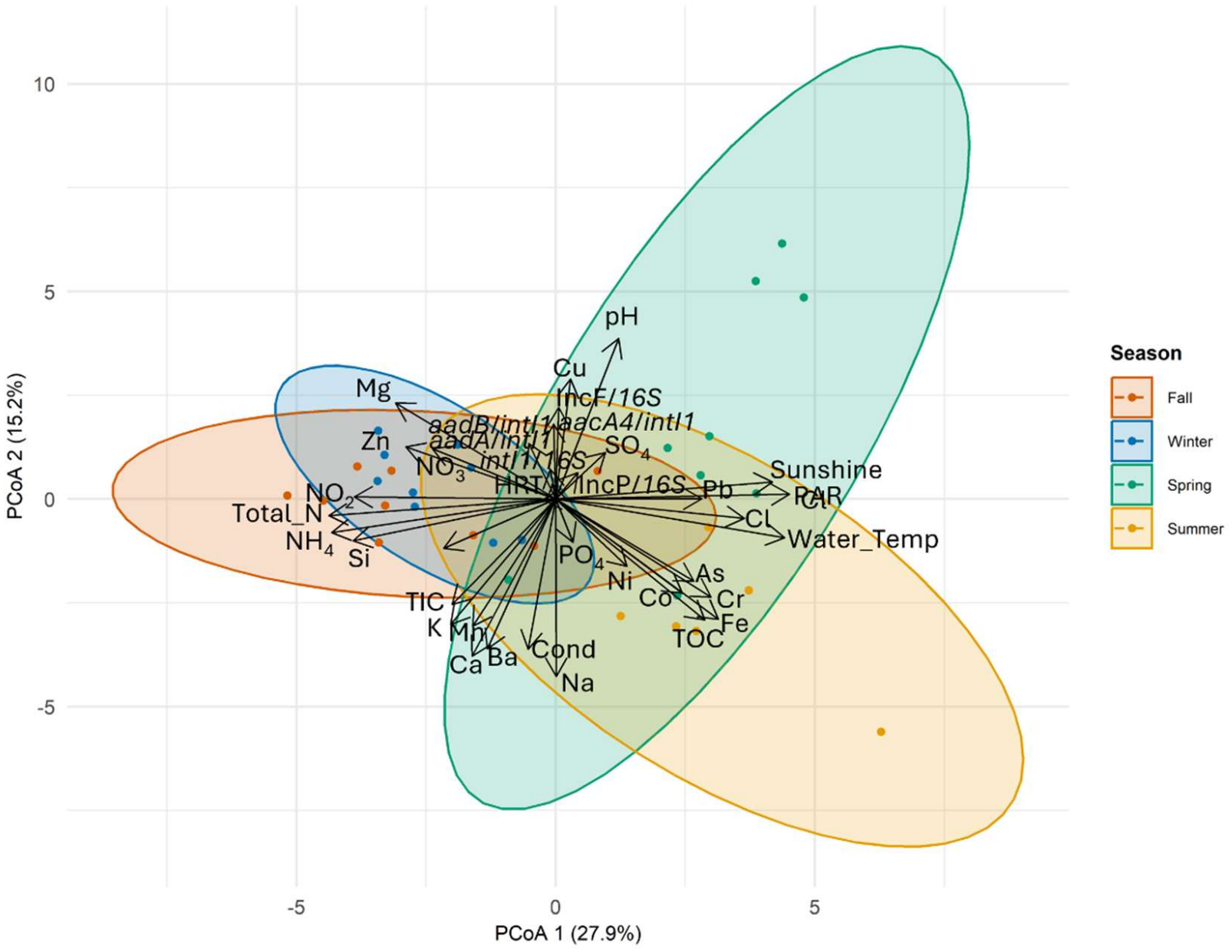
Principal Component Analysis (PCoA) presenting the differences in the distribution of physicochemical values and ARG/MGE abundances in the ponds’ outlets depending on the season. Ellipses indicate seasons.

### Seasonal bacterial communities’ changes

We were intrigued by the relatively low variation in ARG/MGE relative abundances in the water passing through the CW ponds. We analyzed the bacterial community composition in the water from a single month in the middle of each season: October 2024 (fall), January 2025 (winter), April 2025 (spring), and July 2025 (summer) using full-length 16S rRNA gene metabarcoding. The abundance of the fifty most prevalent bacterial families in the samples is presented on a microbial community heatmap (Fig. 7). This heatmap clearly shows a shift in bacterial community composition as water flowed through the WWTP-CW system, regardless of the season. The composition of the bacterial communities in the water samples collected at the WWTP outlet and the ponds’ inlet were similar, as were the communities in the ponds’ outlet. However, in October, the bacterial communities in the ponds’ inlet and pond B1 appeared closer to those in ponds B2 and B3. The bacterial communities in the three ponds were more different from the bacterial communities in the water samples collected at the WWTP inlet. Bacterial families such as Bacteroidaceae and Coprobacillaceae, abundant in Human feces, and Filifactoraceae, typical of the human oral cavity, are prevalent at the WWTP inlet but tend to disappear in the WWTP-CW system. Meanwhile, the relative abundance of other families typical from freshwater environments, such as Fluviibacteraceae and Methylophilaceae, increases as the water approaches the ponds’ outlets. In April and July, bacteria from the Comamonadaceae and Burkholderiaceae families, which degrade plant-derived organic matter, and bacteria from the photosynthetic Nostocaceae family are particularly abundant at the three ponds outlets.

**FIG 7.**
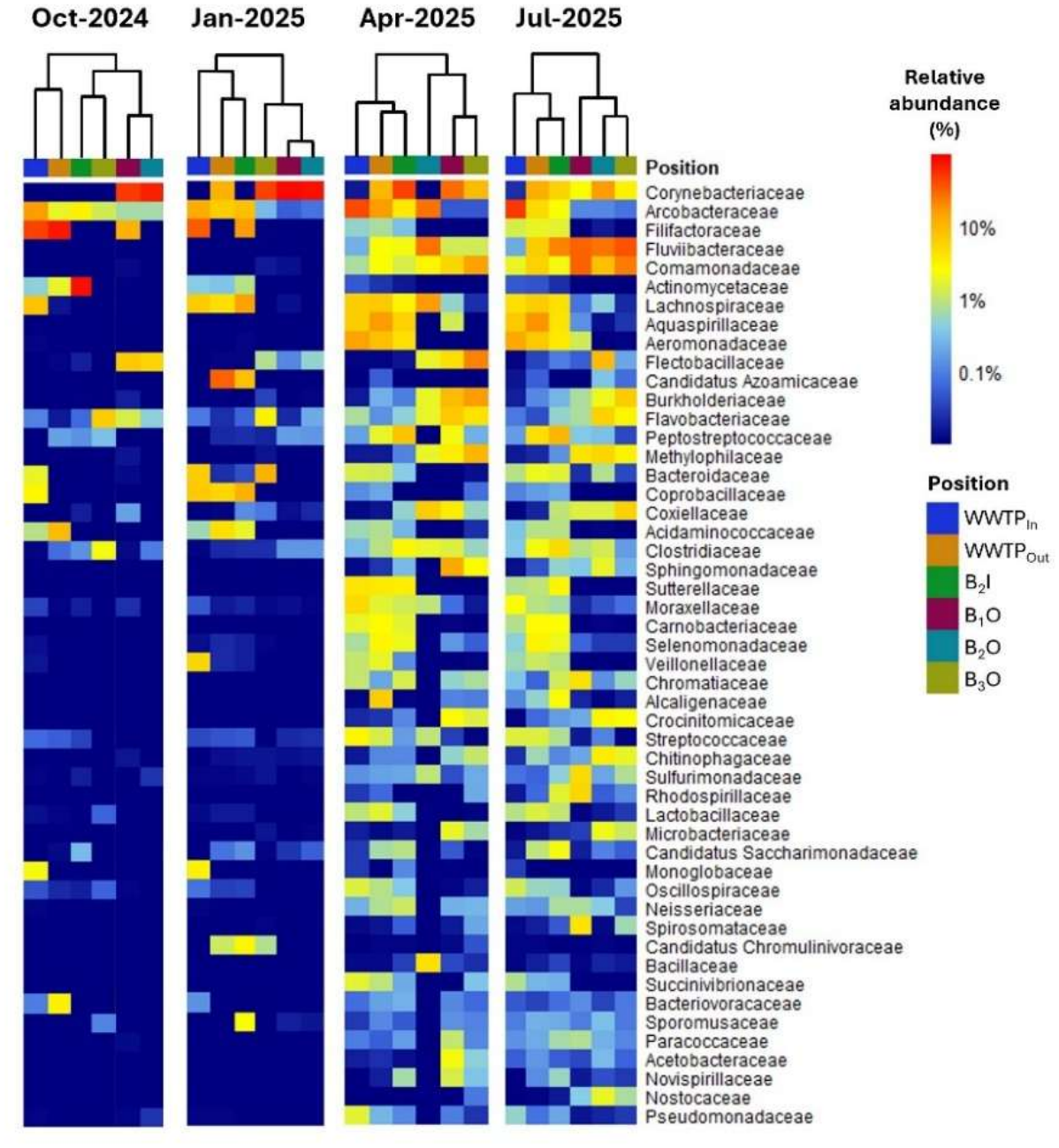
Microbial community heatmap at the family level of water collected at the study site during 4 sampling campaigns (1 per season).

The PERMANOVA summarized in Table S6 revealed a significant difference between each of the 24 sequenced samples (*p* = 0.001). Around 52.1% of the variability could be explained by the spatial (sampling point, 31.7%) and temporal (season, 20.4%) parameters. The betadisper tests were not significant, meaning the modification in the composition of the microbial community from the water flowing through the WWTP-CW system were not random (0.7456 for the position and 0.101 for the date).

## DISCUSSION

Large constructed wetlands (CWs) located downstream of urban wastewater treatment plants (WWTPs) remain rare worldwide, primarily due to significant land-use constraints (40,41). According to ecological engineering estimates, effective tertiary nutrient removal by using CWs requires a significant land footprint of about 1 to 2 square meter per capita (42). Consequently, the vast majority of CWs are confined to rural areas or small communities. However, large-scale facilities of international scope have emerged where land availability meets the requirements of environmental restoration. One example is the United States, particularly in Florida, where vast ‘Stormwater Treatment Areas’ totaling over 16,000 hectares are dedicated to phosphorus removal (40). Meta-analyses confirm that these ecosystems, covering an area of more than 10 hectares, exhibit much more stable retention performance than smaller structures (43). In France, low-capacity sites predominate. However, industrial pilot projects, such as the “Zone Libellule” in Saint-Just-Saint-Rambert (0.9 hectare; 5,000 equivalent inhabitants), demonstrate the viability of these infrastructures for reducing xenobiotics and regulating water flows (44). Then, the highly instrumented surface flow constructed wetland, located downstream of the Grand Reims WWTP and spanning 6 hectares, is a unique pilot site.

The Grand Reims CW had a positive impact on water quality from a chemical standpoint, with results that were similar to the average values reported in the literature (45), as evidenced by the significant decrease in the concentration of nitrogen-based molecules (NO_2_, NO_3_, NH_4_, total nitrogen) shown in Fig. 2. The greatest decreases of these compounds occurred during spring and summer, likely because vegetation was most active during these periods and used nitrogen-based molecules as nutrients. The increase in As and Pb concentrations in the water released from the CW is likely due to the CW site’s history (Fig. 1). Before hosting the CW, the land was used as a discharge site for untreated wastewater and tannery sludge containing high concentrations of trace metals for nearly a century(46–48). Currently, as water flows into contact with these soils in the CW, these trace elements are continuously released into the water.

The recast of the Urban Wastewater Treatment Directive represents a significant change in that it incorporates public health and environmental monitoring into European water regulations within a “One Health” framework. Specifically, Article 17 establishes a mandatory surveillance system for antibiotic resistance in large WWTPs with a capacity of at least 100,000 equivalent inhabitants. Recent technical frameworks (50–51) have focused in particular on identifying shared ARG/MGE indicators to be monitored by qPCR in order to harmonize practices across nations.

In the present work, the panel of indicators consisted of MGEs/MGE-related structures, namely class 1 integrons (*intI1*), IncFc and IncP-1α,β conjugative plasmids, and ARGs/integron gene cassettes, namely *aadA*, *aadB,* and *aacA4*. These markers were selected not to focus on clinically relevant determinants of antibiotic resistance, but rather to monitor markers whose environmental relative abundance is high to moderate and may vary according to the anthropogenic pressure. A recent pilot study conducted by the EIONET working group on “Antimicrobial resistance in surface water” demonstrated that monitoring clinically relevant ARGs may be irrelevant. In that study, amplifications of the *bla*_CTX-M-1_ and *vanA* genes in WWTP effluent and river water were below the limit of quantification, 59.5% and 87.3% of the time, respectively, rendering them unreliable as proxies (49). The relevance of the short panel used in the present study was recently demonstrated in a study conducted on the Orne River in northeastern France (17). In that study, the relative abundance of class 1 integrons in the river water increased significantly over long distances, while the relative abundance of IncP-1α,β plasmids remained stable. Meanwhile, shifts in the content of class 1 integrons in the three resistance gene cassettes revealed gradual entries of anthropogenic pollution in the river. This work showed that class 1 integrons and IncP-1α,β plasmids have distinct origins in the Orne River ecosystem and are relevant and complementarity proxies for antibiotic resistance in the environment. In the present study, the relative abundance of several of the monitored ARGs/MGEs decreased according to season and pond in the WWTP-CW system (Fig. 3 and 4), while the CW alone did not affect the relative abundance of these antibiotic resistance proxies (Table 3). As with the chemical parameters, these results align with the low performance of CWs in reducing ARG/MGE abundances reported in the literature (50,51). Although they are discharged into the CW via treated wastewater, the analysis of 22 of antibiotics (data not shown) revealed concentrations above the limits of quantification only for sulfamethoxazole (0.29 ± 0.12 µg L^-1^); however, these concentrations were found to be below the predicted no-effect concentration (0.6-16 µg L^−1^). Therefore, antibiotic selection could not be hypothesized in the CW system (53).

Considering the variation in hydraulic retention time (HRT) across the three ponds, the seasonal effect on water physical and chemical parameters, and the different aquatic plants present in each pond, the stability of the ARG/MGE abundances (Tables 1 and 3) in water flowing through the CW is surprising. Indeed, these various factors were reported as influencing ARG/MGE removal in CWs (50). This stability in the ARG/MGE abundances in the Reims CW is also remarkable given the significant shift in the composition of the water bacterial communities between the ponds’ inlet and outlets (Fig. 6). At the ponds’ inlet, the bacterial communities contained numerous bacteria from the human microbiota. At their outlets, bacteria typical of freshwater environments dominated. These trends are more pronounced in spring and summer, when maximum PAR and water temperature were observed (Table 1). These results suggest two phenomena that may contribute to maintaining the average level of antibiotic resistance in the bacterial communities at the ponds’ outlets: i) the coalescence of the bacterial community from the WWTP effluent-ponds’ inlet with the environmental bacterial community from the CW, each carrying their own ARG/MGE load, and/or ii) the horizontal gene transfer of ARGs/MGEs from bacteria from the WWTP effluent-ponds’ inlet to the environmental bacteria from the CW. Although shifts in the composition of water bacterial communities have been described in other CWs, demonstrations of the horizontal gene transfer of ARGs/MGEs in CW systems remain scarce. Measuring the frequency of these transfers and identifying the mechanisms involved is a critical challenge that must be overcome to understand the fate of antibiotic resistance determinants in CWs and the impact of such systems on receiving environments (50–52).

The precise nature and fate of the ARGs/MGEs released by the WWTP into the CW could be investigated more deeply using complementary and alternative approaches. Although culture-based techniques were not used in the present study, the WHO Tricycle method recommends them (54), and they would provide an excellent opportunity to supplement our investigation with bacteria enumeration, isolation, and characterization. Thus, fecal indicator bacteria, such as total Enterobacterales, carbapenem-resistant or not, could be monitored in the WWTP-CW ecosystem as proxies for the water treatment efficiency in removing pathogens. Total genome or plasmid sequencing of isolates would also allow for molecular epidemiology studies (55,56). Also, quantifying a broader panel of ARGs and MGEs could provide a better understanding of the fate of antibiotic resistance determinants in the CW. For example, the removal of other ARGs, such as the *floR* or *sul*, *tet* and *erm* gene variants, has been studied in other CW systems and in mesocosm-scale experiments (57,58). Molecular methods that could be used for this broader monitoring could be high-throughput quantitative PCR (HT-qPCR) and shotgun metagenomics. HT-qPCR enables the analysis of many ARG/MGE targets in a large number of samples in a single run (59,60). Shotgun metagenomics allow for the identification of ARGs/MGEs without a priori and the reconstruction of metagenome-assembled genomes (MAGs) or plasmid sequences (61). Challenging approaches, such as Hi-C or epic-PCR, allow for the physical linking of DNA molecules within the same cells and identifying the host cells of MGEs carrying ARGs in a water sample (62,63). The studied CW is an open ecosystem and a local fauna habitat colonized by a wide range of animals, including swans and coypus (data not shown). Studying the feces of these wildlife animals could allow to explore their exposure to anthropogenic antibiotic resistance (64). To our knowledge, such a study has not yet been conducted.

In summary, this study examined a six-hectare pilot CW over the course of one year to evaluate the tertiary treatment of wastewater released from the Grand Reims WWTP. The chemical quality of the water flowing through the CW was improved, as evidenced by a reduction in the concentration of nitrogen-based molecules by 38.9% to 99% during spring and summer. The bacterial community composition of the water changed drastically during this time. However, the abundance of the few ARGs/MGEs monitored remained consistent. These results suggest the occurrence of bacterial community coalescence and/or the horizontal transfer of anthropogenic ARGs/MGEs to environmental bacteria. Further analysis is required to distinguish between these hypotheses and to determine what can be the consequences of releasing CW-treated water into ecosystems or reusing it for agricultural irrigation.

## SUPPLEMENTAL MATERIAL

Tables S1 to S6; Figures S1 to S3

## ACKNOWLEDGMENTS

This work was financially supported by the French Ministry of Higher Education through the doctoral grant LUE-AntibiEAU and the Grand Est Region through the Zone Atelier Moselle (ZAM) research network. The Grand Reims and Agence de l’Eau Seine Normandie financially supported this work. The authors declare no competing financial interest.

## Notes

### Competing Interest Statement

The authors have declared no competing interest.

