## Supplemental material for "Fate of antibiotic resistance in a large-scale pilot free-water constructed wetland supplied with treated urban wastewater"

**FIG S1** pH variation between the pond’s inlet and outlets

**FIG S2** Correlation matrixes between the selected microbiological markers using the Spearman correlation test

**Table S1** Primers and probes used in this study for 16S rRNA gene and ARG/MGE quantification

**Table S2** Methods and devices used to quantify physical and chemical parameters

**Table S3** Comparison of physical and operational parameters through the ponds and seasons in the study site using type II ANOVA tests and post-hoc comparisons on margin means.

**Table S4** Results of the physical and operational Pearson correlation tests performed in the study

**Table S5.** Tests and post-hoc tests used for comparing 16S rRNA gene and ARG/MGE abundances between the inlet and the three oulets of the ponds

**Table S6** Summary of the PERMANOVA (F values) assessing the effects of the parameters “sampling point” and “sampling date”, as well as their combined effects, on the microbial community composition

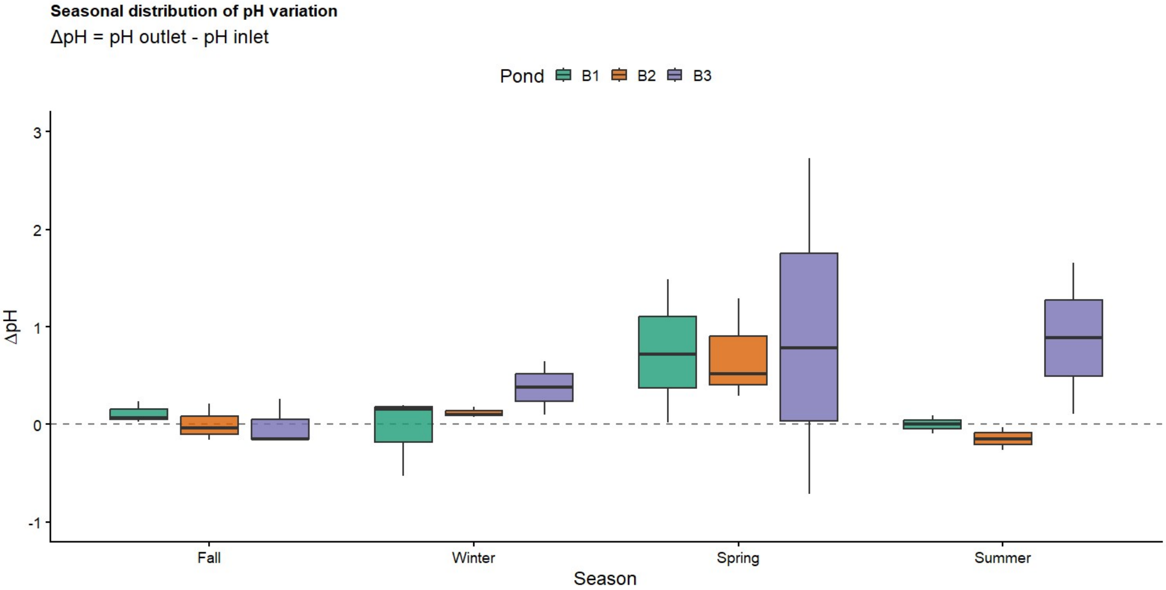


**FIG S1** pH variation between the pond’s inlet and outlets

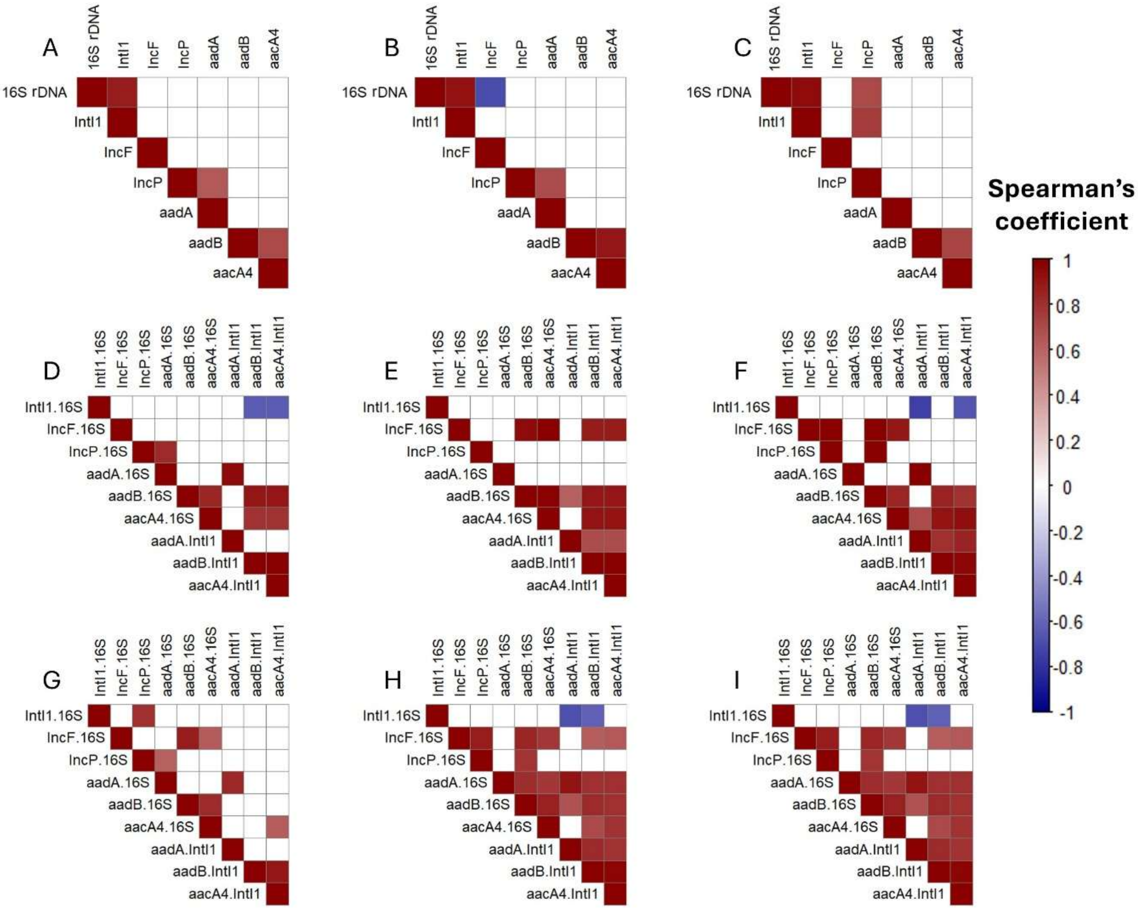


**Caption of Figure S2 parts A to F:**

| | Pond B1 Outlet | Pond B2 Outlet | Pond B3 Outlet |
| --- | --- | --- | --- |
| [Markers] (copies $mL^{-1}$) | A | B | C |
| Normalized [Markers] (copies *16S* $rDNA^{-1}$ or copies $intl1^{-1}$) | D | E | F |
| Variation% (inlet-outlet) of the normalized concentrations | G | H | I |

**FIG S2** Correlation matrixes between the selected microbiological markers using the Spearman correlation test

| **Target** | | | **Primers/Probes** | | **Annealing temperature (°C)** | **Ref.** | **DNA standard** |
| --- | --- | --- | --- | --- | --- | --- | --- |
| **Name** | Gene/Region | Type | Name | Sequence (5'->3') | | | |
| **16S rRNA** | V3-V4 region | Eubacteria marker | 341F | CCTACGGGAGGCAGCAG | 60 | Nadkarni et al. (2002) | pBELX-2 |
| | | | 518R | ATTACCGCGGCTGCTGG | 60 | Muyzer et al. (1993) | |
| **Class 1 integron** | intI1 | MGE family | intI1LC1 | GCCTTGATGTTACCCGAGAG | 60 | Barraud et al. (2010) | pBELX-3 |
| | | | intI1LC5 | GATCGGTCGAATGCGTGT | | | |
| | | | intI1 probe | ATTCCTGGCCGTGGTTCTGGGTTTT | | | |
| **IncFc plasmids** | traI | MGE family | IncFc-F | ATGAAYGARCGCTACTGGAC | 60 | This work | pBELX-3 |
| | | | IncFc-R | TCCTGTGCVSTGTTCTGCTG | | | |
| **IncP-1 plasmids** | trfA | MGE family | trfa2-1 | CGAAATTCRTRTGGGAGAAGTA | 60 | Götz et al. (1996) | pBELX-3 |
| | | | trfa2-2 | CGYTTGCAATGCACCAGGTC | | | |
| **aacA4** | | ARG (Class 1 integron gene cassette) | aacA4-F | ACGCCCGACACTTGCTGACG | 60 | Stalder et al (2014) | pBELX-2 |
| | | | aacA4-R | ACCATCCGTCCCCGCTTCCA | | | |
| **aadA1** | | ARG (Class 1 integron gene cassette) | aadA-F | GTTGTGCACGACGACATCATT | 60 | Zhu et al. (2013) | pBELX-2 |
| | | | aadA-R | GGCTCGAAGATACCTGCAAGAA | | | |
| **aadB** | | ARG (Class 1 integron gene cassette) | aadB-F2 | GCCTCTCGCCGGGAAACGTC | 60 | Stalder et al (2014) | pBELX-2 |
| | | | aadB-R2 | TCTGGATCGGTGGGGGCTGG | | | |

**Table S1** Primers and probes used in this study for 16S rRNA gene and ARG/MGE quantification

| Parameter | Method/Device |
| --- | --- |
| **Duration of sunshine. rainfall** | Météo-France data |
| **PAR** | Weather station (WatchDog 2700) |
| **Water flow** | MAG8000. SIEMES |
| **pH, conductivity, water température** | CTD-Diver |
| **N-NH4$^+$** | Spectrophotometer. Nessler method (HACH DR 2400) |
| **Total inorgnic carbon, Total organic carbon, total nitrogen** | TOC-meter (Shimadzu. TOC-VCSH/TNM 1) |
| **Anions: $NO_3$, $NO_2$, $PO_4$, $SO_4$, Cl** | Ionic chromatography (Thermo Fischer Scientific. Dionex iCS 6000) |
| **Cations: Ca, K, Mg, Na, Si** | ICP OES (Thermo Fischer Scientific. ICAP 6300 duo) |
| **As, Ba, Cd, Co, Cr, Cu, Fe, Mn, Ni, Pb, Zn** | ICP MS (Thermo Fischer Scientific. iCAP Q) |

**Table S2** Methods and devices used to quantify physical and chemical parameters

| Parameter | | | Sunshine duration | | Quantity of Photosynthetically Active Radiation | | Rainfall volume | | Water temperature | | Hydraulic Retention Time | | ΔpH | |
|---|---|---|---|---|---|---|---|---|---|---|---|---|---|---|
| **Comparison** | | | **p-value** | **Post-hoc** | **p-value** | **Post-hoc** | **p-value** | **Post-hoc** | **p-value** | **Post-hoc** | **p-value** | **Post-hoc** | **p-value** | **Post-hoc** |
| **Each season between them** | **Pond 1** | | - | - | - | - | - | - | 0.0003 | Fall-Spring: 0.043<br>Fall-Summer: 0.011<br>Winter-Spring: 0.003<br>Winter-Summer: 0.0009 | 0.025 | Fall-Winter: 0.044 | 0.4730 | NS |
| | **Pond 2** | | - | - | - | - | - | - | 0.0003 | Fall-Summer: 0.012<br>Winter-Spring: 0.004<br>Winter-Summer: 0.0009 | 0.178 | NS | 0.4947 | NS |
| | **Pond 3** | | - | - | - | - | - | - | 0.0001 | Fall-Spring: 0.035<br>Fall-Summer: 0.006<br>Winter-Spring: 0.002<br>Winter-Summer: 0.0004 | 0.070 | NS | 0.3188 | NS |
| | **Overall** | **Raw data** | 0.007 | Fall-Spring: 0.005<br>Winter-Spring: 0.037 | 0.003 | Fall-Spring: 0.005<br>Fall-Summer: 0.022<br>Winter-Spring: 0.013 | 0.279 | NS | $7.17*10^{-8}$ | - | 0.005 | NS | 0.1141 | NS |
| | | **Ponds mean** | - | - | - | - | - | - | 0.006 | Fall-Summer: 0.035<br>Winter-Spring: 0.018<br>Winter-Summer: 0.009 | 0.073 | NS | 0.1069 | NS |
| **Each pond between them** | **Fall** | | - | - | - | - | - | - | 0.987 | NS | 0.555 | NS | 0.9692 | NS |
| | **Winter** | | - | - | - | - | - | - | 0.969 | NS | 0.047 | B1-B3: 0.003 | 0.7339 | NS |
| | **Spring** | | - | - | - | - | - | - | 0.977 | NS | 0.330 | NS | 0.9036 | NS |
| | **Summer** | | - | - | - | - | - | - | 0.977 | NS | 0.004 | B1-B3: 0.046 | 0.2758 | NS |
| | **Overall** | **Raw data** | - | - | - | - | - | - | 0.974 | - | 0.002 | NS | 0.4797 | NS |
| | | **Seasons mean** | - | - | - | - | - | - | 0.993 | NS | 0.009 | B1-B3: 0.009 | 0.4739 | NS |

**Table S3** Comparison of physical and operational parameters through the ponds and seasons in the study site using type II ANOVA tests and post-hoc comparisons on margin means.

NS: Non-significant ; - : Non-tested

| **Parameter 1** | **Parameter 2** | **Rho** | ***p-value*** |
| --- | --- | --- | --- |
| Water temperature B1 | Sunshine | 0.65 | 0.034 |
| | PAR | 0.84 | 0.003 |
| | Rain | -0.15 | 0.673 |
| Water temperature B2 | Sunshine | 0.61 | 0.052 |
| | PAR | 0.80 | 0.005 |
| | Rain | -0.15 | 0.654 |
| Water temperature B3 | Sunshine | 0.65 | 0.034 |
| | PAR | 0.84 | 0.003 |
| | Rain | -0.15 | 0.673 |
| Sunshine | PAR | 0.96 | $2.2*10^{-16}$ |
| Sunshine | Rain | -0.52 | 0.084 |
| PAR | Rain | -0.41 | 0.184 |

**Table S4** Results of the physical and operational Pearson correlation tests performed in the study

Rho: Pearson’s coefficient

| **Marker abundance** | **Season** | **Mean comparison test (p-value)** | **Post-hoc test** |
|---|---|---|---|
| *16S rDNA*/mL | Fall | ANOVA ($2.61 \times 10^{-13}$) | Tukey |
| | Winter | ANOVA ($5.7 \times 10^{-13}$) | Tukey |
| | Spring | ANOVA ($1.57 \times 10^{-12}$) | Tukey |
| | Summer | Welch ($5.47 \times 10^{-7}$) | Games-Howell |
| Class 1 integrons (*intI1*)/mL | Fall | ANOVA ($2.61 \times 10^{-13}$) | Tukey |
| | Winter | Kruskal-Wallis ($2.61 \times 10^{-13}$) | Dunn |
| | Spring | Kruskal-Wallis ($2.61 \times 10^{-13}$) | Dunn |
| | Summer | ANOVA ($2.61 \times 10^{-13}$) | Tukey |
| IncF plasmids/mL | Fall | Welch ($2.93 \times 10^{-5}$) | Games-Howell |
| | Winter | ANOVA (0.0449) | Tukey |
| | Spring | ANOVA (0.183) | Tukey |
| | Summer | Welch (0.134) | Games-Howell |
| IncP-1 plasmids/mL | Fall | Kruskal-Wallis (0.0181) | Dunn |
| | Winter | ANOVA ($2.26 \times 10^{-7}$) | Tukey |
| | Spring | Welch ($1.16 \times 10^{-5}$) | Games-Howell |
| | Summer | Welch (0.0114) | Games-Howell |
| *aacA4/intI1* | Fall | Welch (0.214) | Games-Howell |
| | Winter | ANOVA (0.00359) | Tukey |
| | Spring | Kruskal-Wallis (0.498) | Dunn |
| | Summer | Welch (0.00945) | Games-Howell |
| *aadA/intI1* | Fall | Welch (0.0868) | Games-Howell |
| | Winter | ANOVA ($2.86 \times 10^{-4}$) | Tukey |
| | Spring | Welch ($2.57 \times 10^{-8}$) | Games-Howell |
| | Summer | Kruskal-Wallis (0.00163) | Dunn |
| *aadB/intI1* | Fall | ANOVA ($2.03 \times 10^{-5}$) | Tukey |
| | Winter | ANOVA ($1.82 \times 10^{-6}$) | Tukey |
| | Spring | ANOVA ($3.8 \times 10^{-5}$) | Tukey |
| | Summer | Welch ($9.8 \times 10^{-5}$) | Games-Howell |

**Table S5.** Tests and post-hoc tests used for comparing 16S rRNA gene and ARG/MGE abundances between the inlet and the three oulets of the ponds

| | **Degree of freedom** | **$R^2$** | **F value** | **Pr (>F)** |
| --- | --- | --- | --- | --- |
| Sampling point | 5 | 0.317 | 1.675 | 0.004 |
| Date | 3 | 0.204 | 1.707 | 0.012 |
| Global (Sampling point + Date) | 8 | 0.521 | 2.042 | 0.001 |

**Table S6** Summary of the PERMANOVA (F values) assessing the effects of the parameters “sampling point” and “sampling date”, as well as their combined effects, on the microbial community composition
